# Full-length transcript sequencing maps RNA isoform diversity in primary human hepatocytes

**DOI:** 10.64898/2026.12.18.775329

**Authors:** Xinyuan Chen, Garima Khandelwal, Zhiyi Zheng, Chenao Qian, Christopher Traini, Akshara Reddi Methukupalli, Stefano Rensi, Ami Lakdawala, Jenea Adams, Forrest Gulden, Emma Laing, Quinn Lu, Jamie Ifkovits

## Abstract

Metabolic Dysfunction-Associated Steatotic Liver Disease is the most prevalent chronic liver disease worldwide that can progress to a more severe form of disease, Metabolic Dysfunction-Associated Steatohepatitis, characterized by lipid accumulation, inflammation, and fibrosis. The success of GalNAc-conjugated ASO for targeted delivery to hepatocytes, coupled with clinical demonstration of splicing modulation to upregulate specified transcripts, makes ASOs a promising modality for isoform-specific therapeutics in treating liver diseases. However, transcript-level understanding of human liver transcriptome is currently limited. Here, we deeply profiled the RNA isoform repertoire in primary human hepatocytes from healthy donors and MASLD/MASH patients using Nanopore long-read RNA sequencing. We captured over four hundred thousand transcripts from over seventy thousand genes in primary human hepatocytes and uncovered many novel genes and transcripts. Machine learning-based prediction categorized transcript biotypes and provides a basis for understanding novel transcript function. Differential transcript expression and usage analyses identified disease-specific and nonsense-mediated mRNA decay-sensitive RNA isoform changes. We generated a foundational dataset comprehensively profiling RNA isoform diversity in healthy and diseased primary human hepatocytes and provide a novel resource for developing isoform-specific therapeutics for liver diseases. This dataset supports ongoing efforts to identify new targets and informs targeting strategies for MASLD/MASH.

## Introduction

Metabolic Dysfunction-Associated Steatotic Liver Disease (MASLD) is a hepatic steatosis disease that affects roughly 30-40% of adults globally [1, 2]. MASLD progresses to a more severe form of disease, Metabolic Dysfunction-Associated Steatohepatitis (MASH), featuring steatosis, inflammation, ballooning, with or without fibrosis. Metabolic risk factors, including insulin resistance and adipose dysfunction, drive lipotoxicity, oxidative and ER stress, and inflammation. Together with genetic drivers (PNPLA3, HSD17B13 and others), these factors contribute to disease pathogenesis and progression [3].

Alternative splicing helps maintain liver homeostasis across a growing range of physiological contexts. A growing number of splicing factors, along with their upstream regulators and downstream targets, have been implicated in liver physiology and disease [4]. SRSF3 is a context-dependent splicing regulator of liver health; it is degraded via NEDD8 conjugation in human and mouse MASLD/MASH/cirrhosis, with associated splicing changes, and blocking this degradation partially protects mice from steatosis, fibrosis, and inflammation [5]; its loss then drives early splicing changes in MASLD that persist into hepatocellular carcinoma (HCC) [6], impairs Kupffer cell metabolic and immune function in obesity [7], and promotes liver cancer in mouse hepatocytes [8]. Another RNA binding protein, RBFOX2, maintains cholesterol and lipid homeostasis by controlling Scarb1 alternative splicing in mice liver [9]. Diet-induced obesity reduces RBFOX2 function and causes a Scarb1 isoform switch, and splice-switching oligonucleotides targeting this network reduced liver inflammation and produced an anti-atherogenic lipoprotein profile.

Nonsense-mediated mRNA decay (NMD) is an RNA surveillance process for quality control and regulation of gene expression. NMD targets mRNA transcripts that contain premature termination codons for degradation. For quality control, NMD targets 11% of disease-causing mutations, and about one-third of mutated, disease-causing mRNA [10, 11]. For quantity control, alternative splicing coupled NMD (AS-NMD) regulates nearly 10% of steady state levels of physiological mRNA for tuning gene expression, and dysregulation of NMD pathway can lead to diseases including HCC [12]. The targeting of natural AS-NMD isoforms using ASO provides a unique approach for gene upregulation [13].

ASOs hold promise for isoform-specific liver therapeutics, given that GalNAc conjugation has proven effective for hepatocyte targeting and splicing modulation has been shown in the clinic to upregulate selected transcripts. To develop isoform-specific therapeutics, the very first step is to understand RNA transcript diversity in disease-relevant tissues and cell types. Traditional short-read RNA-sequencing (SRS) is a quantitative method for profiling gene expression, but its limited sequencing read length hinders transcript level understanding. Long-read RNA-sequencing (LRS) resolves this ambiguity by providing end-to-end isoform detection and deciphering more complex splicing events. Recent LRS studies have revealed transcriptome complexity, including novel transcripts and RNA modifications, in liver cancers and cell lines [14–18]. Other works have profiled the liver transcriptome in a humanized mouse model and a duck model of MASLD [19, 20]. However, to our knowledge, there is no LRS data available for primary human hepatocytes (PHHs) derived from patients with MASLD/MASH or healthy population.

In this study, we present an RNA isoform repertoire of PHHs from healthy donors and patients with MASLD/MASH. These primary cells were treated with cycloheximide (CHX) or DMSO control to inhibit translation elongation, which boosts the detection of NMD transcripts, followed by LRS transcriptome profiling. We detected many novel genes and transcripts. Differential gene expression and differential transcript usage analysis uncovered NMD-sensitive and disease-relevant gene and isoform changes. We further validated those CHX-sensitive NMD and intron retention isoforms using RT-qPCR. We also applied machine learning to classify transcript biotypes, which offers a framework for inferring the functions of novel transcripts. Together, these data form a foundational resource describing RNA isoform diversity in healthy and diseased human hepatocytes.

## Results

### An overview of RNA-seq study design for mapping RNA isoforms in PHHs

We categorized 12 PHH donors into diseased group (MASLD/MASH) and healthy control group based on NAS (Steatosis, Inflammation and Ballooning) with NAS ≤ 2 considered as healthy and NAS ≥ 3 considered as diseased [21]. All donors considered healthy controls have a Fibrosis score of 0, while diseased donors have Fibrosis scores ≥ 1. We factored in genotypes of two main genetic drivers of MASH, PNPLA3 (SNP rs738409) and (HSD17B13 rs72613567), prioritized wild type or heterozygous donors for both genes when available. Summary of NAS, fibrosis scores, genotypes together with other demographic information including gender, BMI, age, race, and heavy alcohol use are listed in **Table 1**. We plated PHHs in 2D monoculture and treated cells with DMSO control or CHX at 100ug/ml for 3hrs to inhibit NMD (**Figure 1A**). We then extracted total RNA from PHHs and performed QC on the RIN to ensure all samples met the RNA quality requirement for LRS. All samples from DMSO or CHX treated cells had concentrations of approximately 50 ng/µl or above and RIN ≥ 9.3 with no clear segregation by disease status or treatment (**Supplementary Figure 1A**). We proceeded to Oxford Nanopore LRS using these samples for RNA isoform analysis.

**Figure 1.**
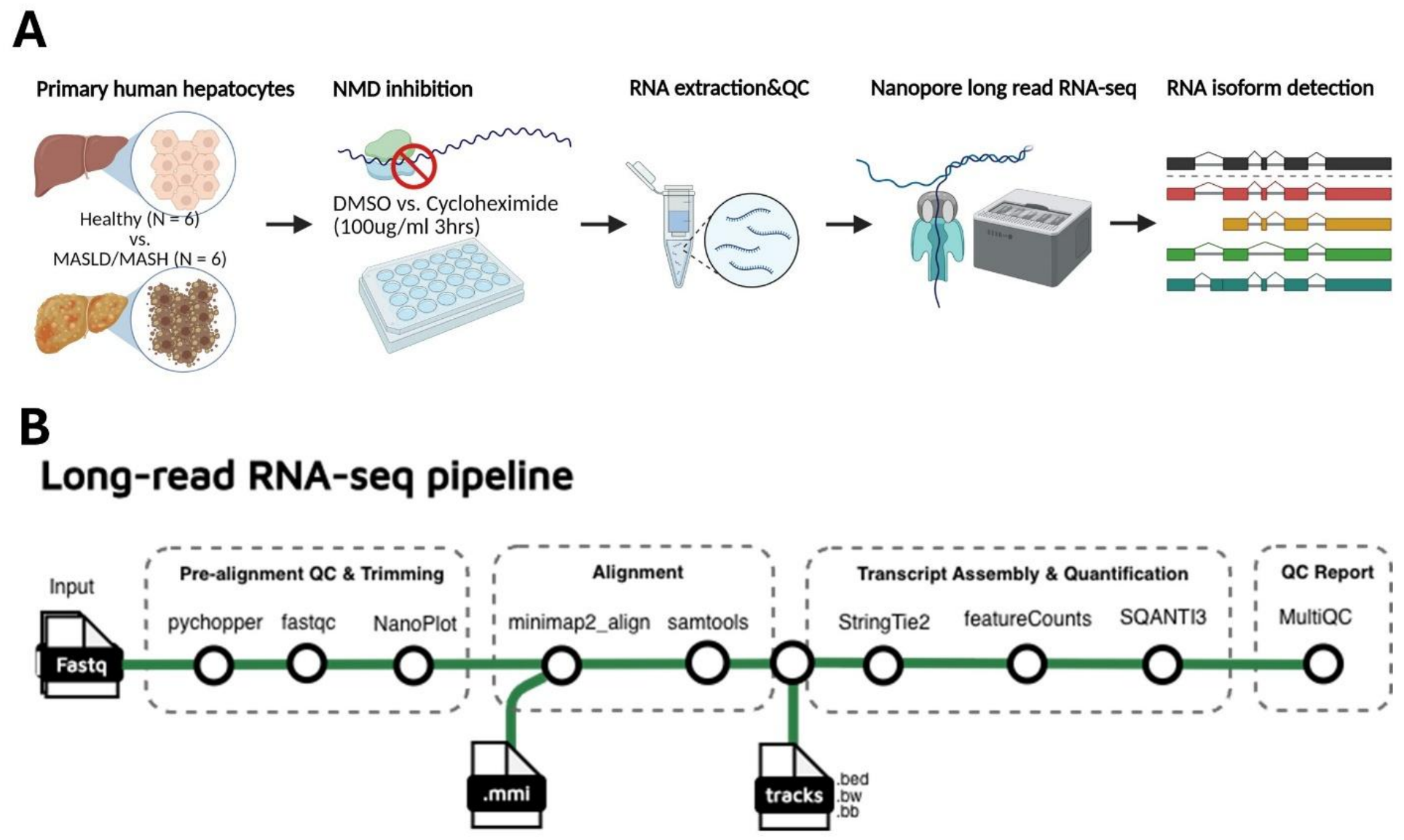
An overview of RNA-seq study design and analysis pipeline for mapping RNA isoforms in PHHs from MASLD/MASH donors and healthy controls. **(A)** Schematics of experimental workflow for PHHs in vitro culture and treatment using CHX or DMSO control, followed by RNA extraction and long-read RNA-seq for isoform level detection. **(B)** Bioinformatics workflow: quality control and trimming (Pychopper, FastQC, NanoPlot); alignment with minimap2, then sorting, indexing and statistics with samtools; and transcriptome creation and per-sample GTF merging with StringTie2 and quantification with featureCounts. Assembled transcripts are then classified with SQANTI3. Run metrics are collected into a MultiQC report, and coverage tracks used for visualization are also generated (bamToBed, genomeCov, bedGraphToBigWig and bedToBigBed).

**Table 1.** Summary table of PHH donor clinical characteristics. With number of donors for each category in parentheses. *C, Caucasian; AA, African American; A, Asian; ** 2+ drinks daily.

| **Category** | **Sex** | **BMI** | **Age y.o.** | **Race\*** | **NAS** | **Fibrosis score** | **Heavy alcohol use\*\*** | **HSD17B13 rs72613567 (A insertion)** | **PNPLA3 rs738409 (C/G)** |
|---|---|---|---|---|---|---|---|---|---|
| Healthy Control (6) | F (4) M (2) | 19.7-36.8 | 23-55 | C (4), AA (1), A (1) | 0-2 | 0 | N (6) | T:T (6) | C:C (6) |
| MASLD/MASH (6) | F (4) M (2) | 21.7-60.6 | 52-66 | C (4), AA (1), A (1) | 3-5 | 1-3 | N (5), Y (1) | T:T (4), T:TA (2) | C:C (5), C:G (1) |

### Long-read transcript landscape in PHHs

The 72 libraries (12 donors, DMSO and CHX, in triplicates) were of consistent quality (**Figure 1B**). Libraries yielded 2.3-19.6 million reads, of which 85-95% mapped to the genome, and 15,000-23,000 genes were detected per library (see Methods). The one library with fewer than 3 million usable reads still detected about 15,500 genes and was retained. In principal component analysis, PC1 separated libraries mainly by treatment, and PC2 separated them by donors (**Supplementary Figure 2A**). Sex, age, ethnicity, NAS and fibrosis stage did not separate libraries. We detected a well-defined poison exon in SRSF3 [22, 23] in LRS to confirm that CHX treatment efficiently and consistently inhibited NMD across PHH donors, and we further cross-validated this observation using semi-quantitative RT-PCR analysis of the SRSF3 poison exon (**Supplementary Figure 3A-B**).

To define the isoform repertoire of PHHs, we assembled a transcriptome from all 72 libraries and classified each transcript against this updated annotation. Before any expression filtering, the StringTie-merged assembly comprised 422,216 transcripts across 72,828 gene loci. SQANTI3 [24] classified 422,055 of these; 91.8% (387,591) were full-splice matches to a reference transcript, 4.6% (19,406) were novel-not-in-catalog and 2.7% (11,512) novel-in-catalog, with the remaining 0.8% spread over six smaller categories (fusion, genic, antisense, intergenic, genic-intron and incomplete-splice-match) (**Figures 2A-B**). Novel transcripts were substantially longer than those matching the reference. The median length was 2,844 bp for novel-in-catalog and 2,324 bp for novel-not-in-catalog transcripts, compared with 984 bp for full-splice matches **(Figure 2C**). Most loci (54.3%, 39,513 of 72,828) held a single transcript, so the median was one isoform per locus. At the other end, 15.0% (10,921) held more than ten isoforms, and one locus held 524 (**Figure 2D**). Loci here are StringTie loci, which can merge neighboring Ensembl genes. Together, this catalog, in which about 7% of transcripts are novel and nearly half of the loci hold more than one transcript, provides the basis for predicting the coding potential and NMD sensitivity of each transcript.

**Figure 2.**
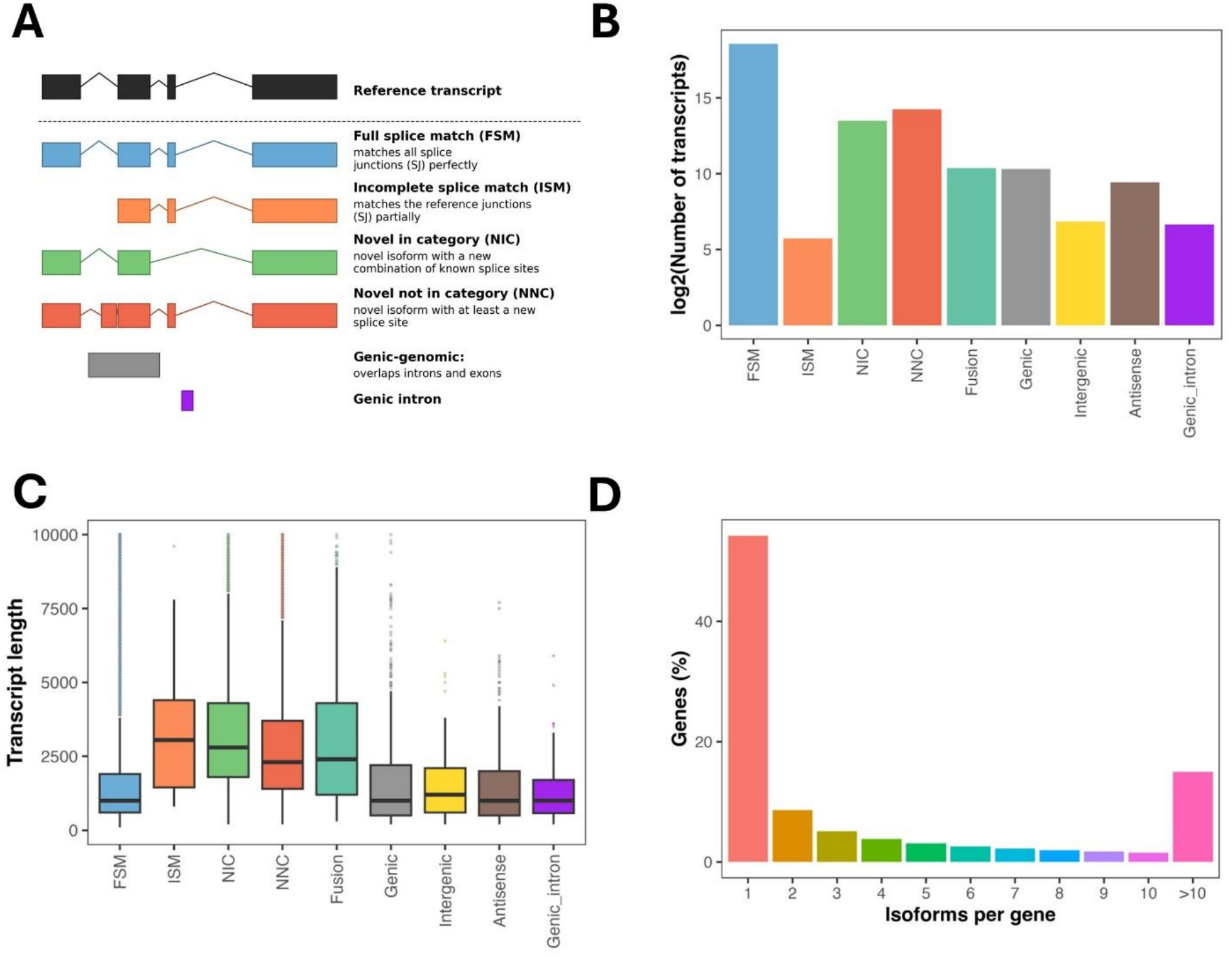
Structural classification of known and novel transcripts in primary human hepatocytes. **(A)** Diagram of structural definitions of full splice match, incomplete splice match, novel in category, novel not in category, genic-genomic, and genic intron transcripts used in SQANTI 3 classification. **(B)** Number of transcripts per structural category, on a log2 scale. **(C)** Distribution of isoforms per gene locus across all 72,828 loci, binned as 1 to 10 and more than 10, as a percentage of loci. **(D)** Transcript length distribution by structural category.

### Machine learning prediction provides a basis for understanding novel transcript function

Sequence type and coding type were predicted for 419,777 transcripts. By sequence type, 240,767 (57.4%) were called cDNA-like and 179,010 (42.6%) ncRNA-like. The classifier makes the two calls independently, so every transcript receives a coding-type call whatever its sequence type, and a transcript can be called both ncRNA-like and protein-coding (see Methods). Across all 419,777 transcripts, the coding-type split is 314,046 protein-coding to 105,731 nonsense-mediated decay (NMD); within the ncRNA-like subset it is 126,983 (70.9%) protein-coding to 52,027 (29.1%) nonsense-mediated decay (**Figure 3A**). The proportion called an NMD substrate varied by structural category, from 7.4% of intergenic transcripts to 47.9% of fusion transcripts (**Figure 3B**).

**Figure 3.**
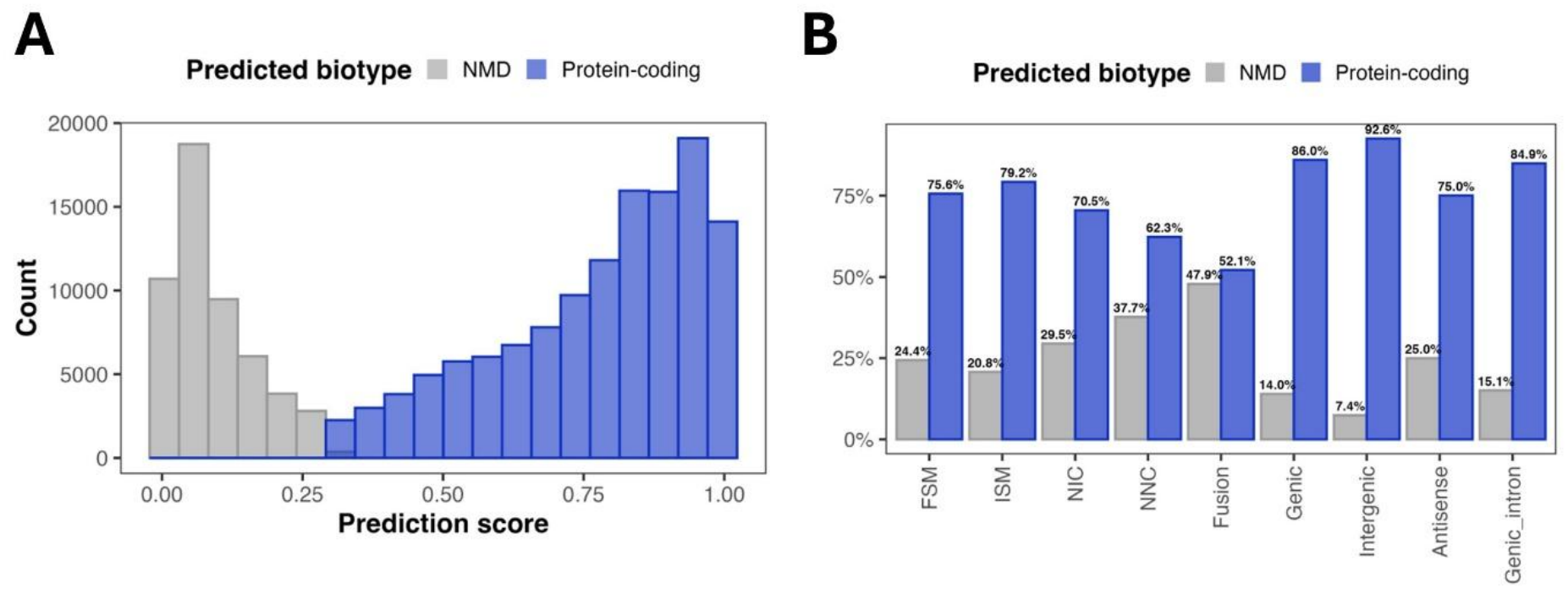
Sequence-based prediction of coding type and NMD-substrate status for 419,777 of the 422,216 assembled transcripts. **(A)** Distribution of the coding-type prediction score for the 179,010 transcripts called ncRNA-like by sequence type, colored by predicted biotype. The two calls are independent, a coding type is returned for every transcript regardless of its sequence type, which is why panel A is restricted to the ncRNA-like subset and panel B is not. **(B)** Percentage of transcripts called protein-coding versus NMD within each SQANTI3 structural category, across all classified transcripts; the percentage is printed on each bar.

### Differential gene expression analysis identified inflammatory profile in MASLD/MASH

We defined differential gene expression (DGE) analysis into four pair-wise comparisons: MASH versus Healthy at DMSO baseline (noted as DMSO), MASH versus Healthy in response to CHX treatment (noted as CHX), CHX versus DMSO in Healthy controls (noted as Healthy), CHX versus DMSO in MASH donors (noted as MASH). About twice as many genes were significant in the CHX versus DMSO treatment comparisons (**Table 2 DGE**; 36 to 38% of the genes passing the filter) as in the MASH versus Healthy disease comparisons (16.5% in each). CHX not only blocks translation globally but also triggers cellular stress responses, which may contribute to this observation. The treatment comparisons are also paired within donor, and thus have more power than the disease comparisons. DGE analysis identified more genes significantly upregulated (2883) compared to downregulated (1601) in the MASH versus Healthy (DMSO) comparison (**Figure 4A**). Hierarchical clustering of the 150 most significant genes in the comparison stated above showed replicates clustered by donors (**Figure 4B**). The six healthy donors sit together in one block, while the MASH donors split into two groups, which points to more heterogeneity among the MASH donors.

**Figure 4.**
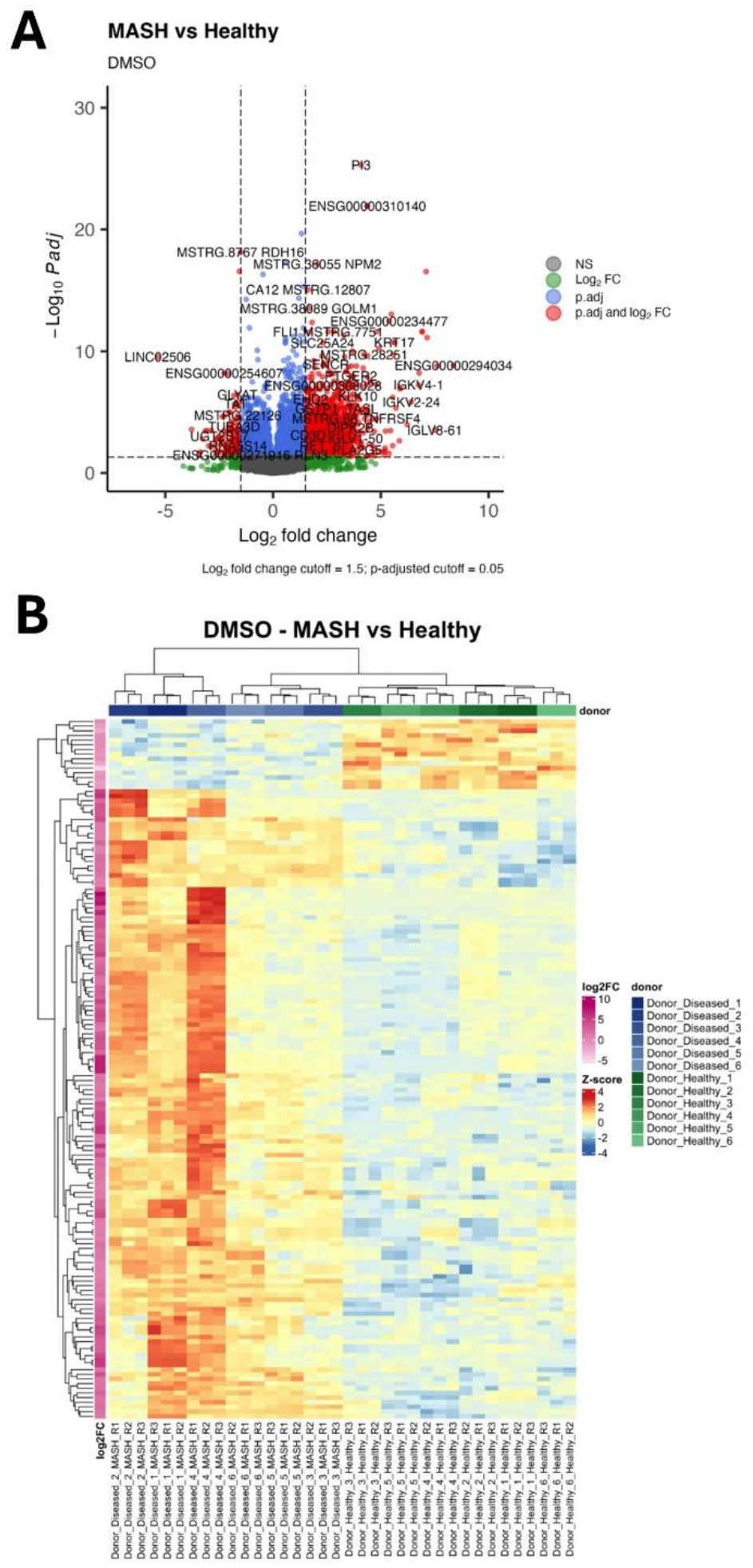
Differential gene expression between MASH and healthy hepatocytes under DMSO vehicle. **(A)** Volcano plot showing the up- and down-regulated genes in MASH versus healthy controls. Points are colored by whether they pass the adjusted P threshold of 0.05, a log2 fold change cutoff of 1.5, both or neither. These coloring thresholds are not the criteria used to count significant genes in Table 2, which applies adjusted P below 0.05 alone. **(B)** Clustered heatmap of the 150 most significant genes, with a donor annotation above the columns and a per-gene log2 fold change annotation beside the rows; values are variance-stabilized counts shown as row Z-scores. The genes were selected from the same comparison, so the clustering illustrates the result and is not an independent test of group separation.

**Table 2.**
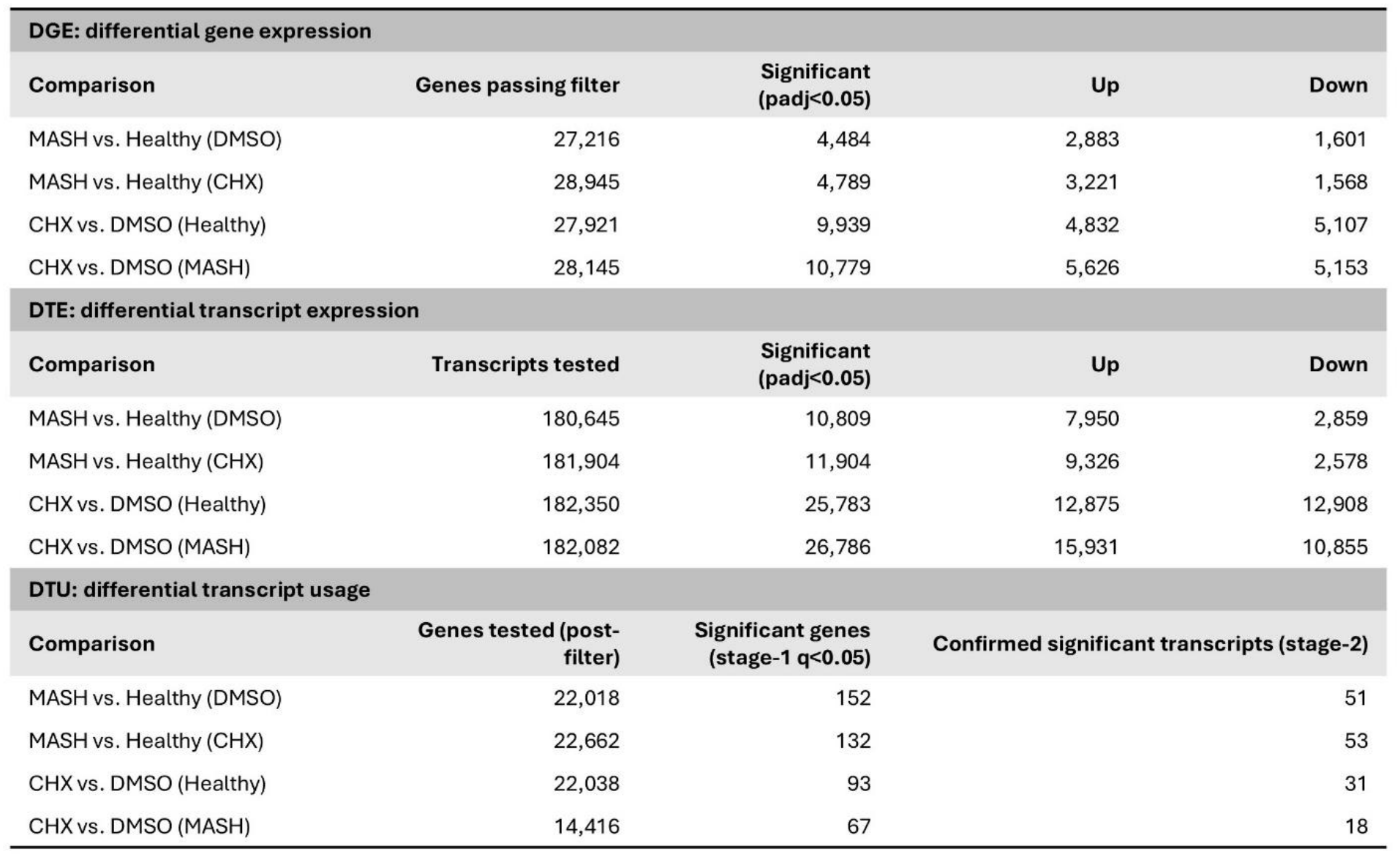
Summary of DGE, DTE and DTU analysis findings.

| **DGE: differential gene expression** |  |  |  |  |
| **Comparison** | **Genes passing filter** | **Significant (padj<0.05)** | **Up** | **Down** |
|---|---|---|---|---|
| MASH vs. Healthy (DMSO) | 27,216 | 4,484 | 2,883 | 1,601 |
| MASH vs. Healthy (CHX) | 28,945 | 4,789 | 3,221 | 1,568 |
| CHX vs. DMSO (Healthy) | 27,921 | 9,939 | 4,832 | 5,107 |
| CHX vs. DMSO (MASH) | 28,145 | 10,779 | 5,626 | 5,153 |
| **DTE: differential transcript expression** |  |  |  |  |
| **Comparison** | **Transcripts tested** | **Significant (padj<0.05)** | **Up** | **Down** |
| MASH vs. Healthy (DMSO) | 180,645 | 10,809 | 7,950 | 2,859 |
| MASH vs. Healthy (CHX) | 181,904 | 11,904 | 9,326 | 2,578 |
| CHX vs. DMSO (Healthy) | 182,350 | 25,783 | 12,875 | 12,908 |
| CHX vs. DMSO (MASH) | 182,082 | 26,786 | 15,931 | 10,855 |
| **DTU: differential transcript usage** |  |  |  |  |
| **Comparison** | **Genes tested (post-filter)** | **Significant genes (stage-1 q<0.05)** | **Confirmed significant transcripts (stage-2)** |  |
| MASH vs. Healthy (DMSO) | 22,018 | 152 | 51 |  |
| MASH vs. Healthy (CHX) | 22,662 | 132 | 53 |  |
| CHX vs. DMSO (Healthy) | 22,038 | 93 | 31 |  |
| CHX vs. DMSO (MASH) | 14,416 | 67 | 18 |  |

Gene Set Enrichment Analysis (GSEA) [25] identified nearly one third of the Gene Ontology Biological Process (GO:BP) [26] sets tested were significantly enriched in the two disease comparisons (31.7% for DMSO - MASH versus Healthy and 33.4% for CHX – MASH versus Healthy) (**Supplementary Figure 4A**). The leading terms concern immune activation, cytokine production and lymphocyte or T cell activation. The two treatment comparisons gave far fewer hits (2.0% in Healthy and 1.9% in MASH). Nucleosome organization, negative regulation of myeloid cell differentiation, antimicrobial humoral response and cellular oxidant detoxification are significant in both treatment comparisons, as are the mitochondrial terms ATP synthesis coupled electron transport, mitochondrial translation and respiratory chain complex assembly (**Supplementary Figure 4B**). Immune terms, including adaptive immune response, T cell activation, cytokine production and immune response signalling, together with blood vessel morphogenesis, were among the top ten enriched gene sets in the DMSO – MASH versus Healthy comparison (**Supplementary Table 1**). Broad sets of more than 500 genes in the ranking, such as cell activation, inflammatory response and locomotion, are excluded by the gene set size limit (see Methods). Together, these immune-related terms indicate that MASH and healthy hepatocytes differ in immune-associated gene expression under vehicle control, although this pattern is not uniform across the MASH donors.

### Differential transcript expression analysis identified CHX-sensitive NMD and intron retention transcripts

At the transcript level, the same pattern seen in gene-level DGE was observed, where twice as many transcripts reached significance in the CHX versus DMSO comparisons (about 14 to 15% of those tested) as in MASH versus Healthy (about 6 to 7%) (**Table 2 DTE**). CHX therefore affects more of the transcriptome than disease status does, at isoform resolution as well as at gene level. Isoform responses within a locus were almost always concordant to CHX treatment, with a few exceptions showing isoforms being upregulated and downregulated within a locus, such as PMS2P11 and FICD (**Figure 5A-B**).

**Figure 5.**
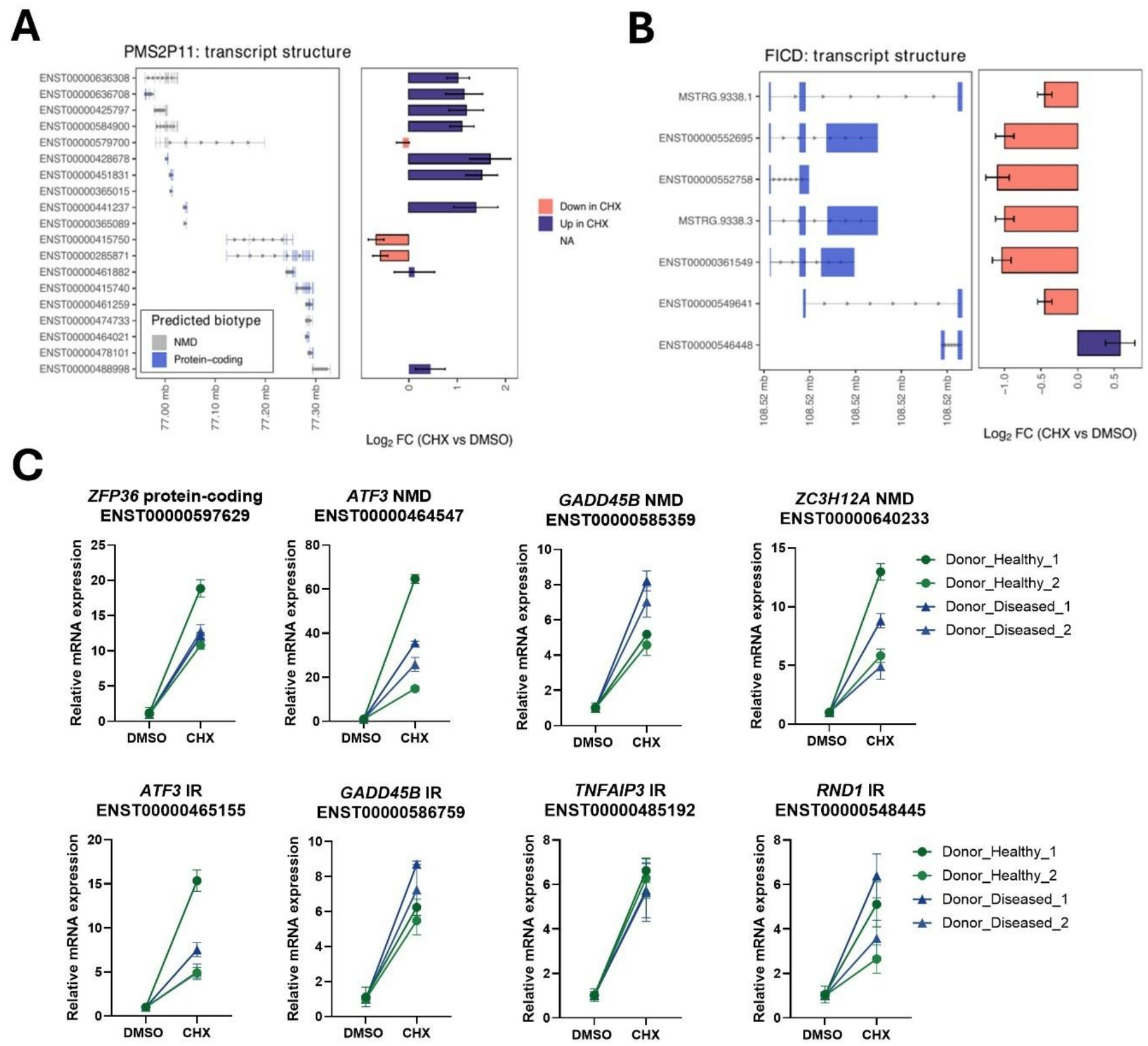
Differential transcript expression identified CHX-responsive transcripts in healthy and diseased PHHs. (A, **B)** Transcript structure and per-transcript log2 fold change for the two StringTie loci carrying both significantly up- and down-regulated transcripts, including *PMS2P11* **(A)** and FICD **(B)**, with exons colored by predicted biotype. **(C)** qPCR analysis of CHX-sensitive protein coding (ZFP36), NMD (ATF3, GADD45B, ZC3H12A) and intron retention (TNFAIP3, ATF3, GADD45B, RND1) transcripts using RNA prepped from PHH treated with CHX or DMSO control. Data are mean ± SD (n = 3).

Screening all 12 donors’ DMSO and CHX samples together, regardless of disease condition, identified 19,705 of the 70,263 transcripts tested. Each showed a significant CHX versus DMSO fold change by the paired Wilcoxon signed-rank test, concordant in direction across every donor, and reached significance in a parallel DESeq2 run (see Methods). Ranking by composite score within each of the four biotype categories yielded a curated panel of 40 transcripts (31 distinct genes; see Methods). Six of these genes (*ATF3*, *GADD45B*, *ZFP36*, *ZC3H12A*, *TNFAIP3* and *RND1*) were taken forward to isoform-specific qPCR.

We performed RT-qPCR validation of 8 CHX-responsive NMD transcripts, including one protein coding transcript in ZFP36, NMD transcripts in ATF3, GADD45B, and ZC3H12A, and intron retention transcripts in TNFAIP3, ATF3, GADD45B, and RND1 (**Figure 5C**). We analysed CHX-treated and DMSO control samples from two healthy and two diseased donors and found a consistent upregulation of all eight transcripts examined in all donors, although there are noticeable variations in donor responses dependent on transcripts. These qPCR results are in line with transcript expression detected by LRS (**Supplementary Figure 5A**). Given CHX treatment is known to shift RNA expression globally, we compared multiple housekeeping gene expression upon CHX treatment. We selected HPRT1 as the housekeeping reference in qPCR analysis, given no significant differences were found in Ct values in CHX versus DMSO when various RNA input was used (**Supplementary Figure 5B**).

### Differential transcript usage analysis captures RNA isoform switches

After DRIMSeq [27] filtering, 22,018 genes were tested under DMSO, 22,662 under CHX and 22,038 in healthy donors, and 14,416 StringTie loci in MASH donors. In the differential expression analysis, 27,216 to 28,945 genes passed the expression filter (**Table 2 DTU**). Stage-1 screening called far fewer genes (152 under DMSO, 132 under CHX, 93 in Healthy donors and 67 in MASH donors), or 0.4 to 0.7% of those tested. At stage 2, 18 to 53 transcripts per comparison were confirmed. Differential isoform usage is much rarer in these data than differential gene expression.

The most significant gene in each treatment-effect comparison is a StringTie-defined locus - MSTRG.19480 in Healthy donors, which contains Ensembl *PAF1* transcripts alongside novel models, and MSTRG.2352 in MASH donors, which merges *H2AC20* and *BOLA1* transcripts with novel models. Each shows a clear shift in isoform proportions under CHX (**Figures 6A-B**). Seven genes were shared between the two treatment-effect comparisons, against 93 called in Healthy group and 67 in MASH group (**Figure 6C**). MASH group also yielded fewer called genes and was fitted on fewer units (14,416 loci against 22,038 genes), so the overlap reflects differences in detection as much as disease-specific isoform regulation. The two disease-effect comparisons overlapped more: 82 genes were shared, against 152 called under DMSO and 132 under CHX (**Figure 6D**), so more than half of the genes called under either treatment were also called under the other.

**Figure 6.**
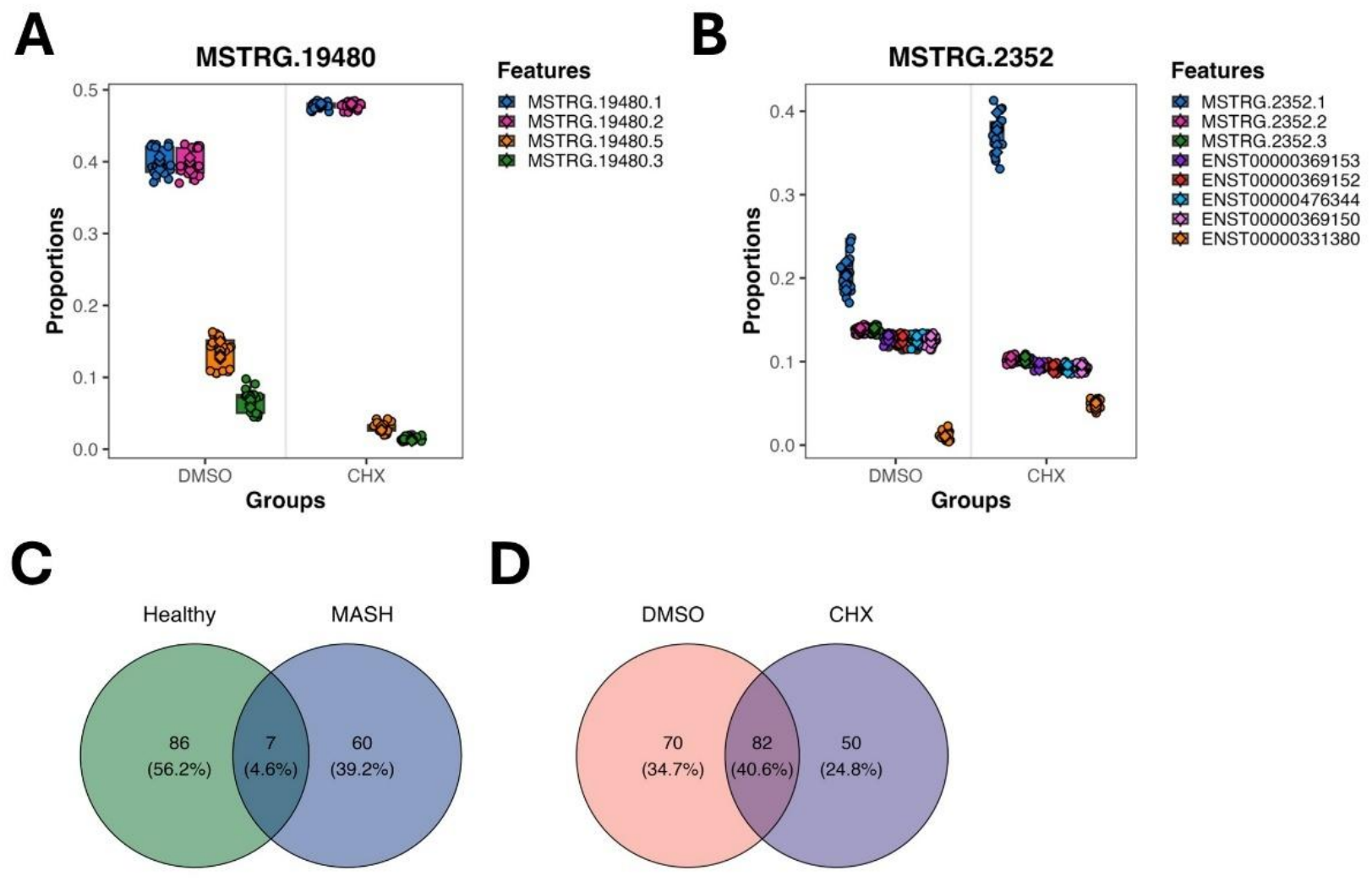
Differential transcript usage analysis captures isoform switches. DTU was modeled with DRIMSeq and subjected to stageR two-stage FDR control at a target FDR of 0.05. **(A, B)** Transcript proportions under DMSO and CHX for the most significant gene in each treatment-effect comparison: MSTRG.19480 in Healthy donors **(A)** and MSTRG.2352 in MASH donors **(B)**. Boxes show the distribution across the libraries in that comparison and points are individual libraries, colored by transcript. **(C)** Overlap of genes reaching stage-1 significance in the two treatment-effect comparisons (Healthy and MASH, CHX versus DMSO), matched by gene identifier (Ensembl genes for Healthy, StringTie loci for MASH). **(D)** Overlap of genes reaching stage-1 significance in the two condition-effect comparisons (MASH versus Healthy, under DMSO and under CHX).

*PNPLA3* is a useful example (**Supplementary Figure 6A**). Its dominant isoform, ENST00000406117, is annotated as a NMD transcript, and its share of gene-level expression falls from a mean of 82.5% to 74.0% under CHX in Healthy donors. *PNPLA3* passes stage-1 screening in that comparison (gene-level adjusted P = 6.9 × 10⁻⁵), but the isoform is not confirmed at stage 2; its proportion varies too little across samples to pass the standard-deviation filter described in the Methods, so its stage-2 adjusted P is set to 1. We show it as an example of a usage shift at a liver-disease gene, not as a confirmed DTU event.

## Discussion

Long-read RNA-seq of PHHs from MASH and healthy donors, paired with CHX to inhibit NMD, gives an isoform-level view of disease-associated expression and of CHX-responsive expression. The data highlight two signals: an inflammatory program that differs between MASH and healthy PHHs in cultures with no deliberately added immune or non-parenchymal cells, and the presence of a CHX-responsive transcriptome from which candidate NMD substrates were drawn.

### Transcript diversity and annotation completeness

Full-splice-match isoforms dominated the transcript landscape (91.8%), indicating that the assembled transcripts largely match the existing reference annotation rather than representing a predominantly novel transcriptome. Because incomplete-splice-match transcripts are almost absent (53 of 422,055), this proportion may partly reflect the assembly step, which can absorb truncated reads into full-length models. Nonetheless, a minority of transcripts (7.3% novel-not-in-catalog and novel-in-catalog combined, together with smaller fusion, antisense and intergenic fractions) correspond to splicing events or loci absent from the reference. SQANTI3 was run without orthogonal evidence, so nothing independent of the reference annotation supports their transcription start or polyadenylation sites (see Methods). Nearly half of loci carry more than one isoform (45.7%, and 15.0% carry more than ten), which makes isoform-level analysis worthwhile, since gene-level counts would miss this complexity (Figure 2D).

### MASH is associated with a distinct inflammatory transcriptional program

Thousands of genes were called significant between MASH and Healthy donors under vehicle treatment alone, although this count is an upper bound because the three culture replicates of each donor were analysed as independent samples. Enrichment is weighted toward terms for adaptive immune response, T cell and lymphocyte activation and cytokine production, together with a vascular term (blood vessel morphogenesis), all of which are elevated in MASH. This is consistent with the established role of chronic low-grade inflammation and immune cell recruitment in MASH pathophysiology [28, 29] (Supplementary Figure 4A-B). Cultures were prepared by thawing cryopreserved PHH vials directly from the vendor (see Methods), and immune or non-parenchymal cells were not added to the cultures, but we cannot rule out a small contribution from residual non-parenchymal cells in the donor preparations: immune and endothelial markers (*IGKC*, *CD2*, *PECAM1* and *PTPRC*) are higher in MASH donors, whereas hepatocyte markers (*ALB*, *APOB* and *TTR*) are unchanged.

### CHX reveals a large NMD-sensitive and stress-response transcriptome

CHX altered roughly twice as many genes as disease status did, in both Healthy and MASH donors. CHX is used here specifically to inhibit NMD, allowing detection of transcripts normally degraded by this pathway, but it also blocks translation elongation globally. Protein-synthesis inhibitors, CHX included, are well documented to superinduce immediate-early gene transcription through this separate mechanism [30]. The candidate panel reflects this dual biology, which is dominated by immediate-early genes (*FOS*, *JUN*, *IER2*, *IER3* and *EGR1*) [31] and inflammatory mediators (*CXCL1*, *CXCL2*, *CXCL8*, *TNFAIP3*, *CCL2*, *CCL3* and *ICAM1*) [32]. Both groups include genes that could be direct NMD substrates and genes that are classic stress responders. Their CHX-responsiveness should therefore be attributed to both mechanisms, not to NMD inhibition alone. Consistent with a genuine NMD component, *SRSF3*, whose autoregulatory isoform is one of the longest-established endogenous NMD targets [22, 23], shows increased read coverage over that isoform under CHX across donors (Supplementary Figure 3).

### Potential opportunity for NMD mechanism based therapeutic targeting

NMD and intron retention isoforms may limit functional protein output from a gene. One potential strategy to correct or restore gene function is to upregulate NMD or intron-retained isoforms through oligonucleotide therapeutics. One such example is ZC3H12A (MCPIP1/Regnase-1), an RNase that degrades inflammatory mRNA including C/EBPβ [33]. It is induced in human fibrotic liver and inhibits stellate cell activation by regulating TGFB1 [34]. Mcpip1 also contributes to hepatic metabolic homeostasis in fasting and high-fat-diet mouse models [35]. We validated the upregulation of an NMD transcript of ZC3H12A upon CHX treatment, a potential protective strategy for suppressing fibrosis and inflammation in hepatic injury. Other evidence also supports restoring or upregulating TNFAIP3 (A20) and RND1 as protective strategies in liver injury and HCC [36, 37].

### Limitations

One caveat of this study is the CHX confound. CHX is a protein synthesis inhibitor that blocks translational elongation. CHX treatment is an established strategy for identifying NMD substrates by transcriptional profiling [38], and has been used in long-read transcriptome designs that pair CHX-treated and untreated samples [39]. It is a widely used tool but frequently triggers immediate early gene responses through transcriptional superinduction. Future work should include orthogonal approaches for specific NMD inhibition, such as SMG1 inhibitor or UPF1 knockdown, to cross-validate the NMD and intron retention effects seen in the transcripts validated.

## Materials and methods

### Primary human hepatocytes culture and NMD inhibition

Isolated PHHs were acquired from LifeNet Health with proper consent for genetic testing. Donors were categorized into healthy and diseased groups based on NAS (Steatosis, Inflammation and Ballooning) with NAS ≤2 considered as healthy and NAS ≥3 considered as diseased. All donors considered healthy controls with a Fibrosis score of 0, while diseased donors have Fibrosis scores ≥1. Cell culture media were prepared freshly before thawing and plating PHH. Maintenance media were prepared with Williams’ E medium (Thermo A1217601), 1x Insulin-Transferrin-Selenium (Life Technologies 41400-045), Pen/Strep/L-Glutamine (Sigma G1146-10X5ML), 100nM Dexamethasone (Thermo A13449), and 1x Glutamax (Thermo 35050-061). Plating media were prepared using Maintenance media supplemented with 10% Heat Inactivated FBS (Thermo 16140071), and Thawing media were prepared with plating media further supplemented with 30% Percoll (Sigma P1644-100mL). PHH cryostock stocks were thawed in 37C water bath with gentle agitation until small ice crystals remain and poured into a 50ml conical tube containing 45ml thawing media. The vial was rinsed 3 times with 1 ml plating media and added to the suspension, and the cell suspension was slowly mixed by rocking the tube back and forth three times, followed by centrifugation 170g for 20min at room temperature with slow acceleration and deceleration. After pouring off the supernatant, cell pellet was resuspended gently in 25ml plating media followed by centrifugation at 100g for 5min. Supernatant was discarded and the cell pellet was resuspended gently in 5 ml plating media. Cells were counted manually with a hemacytometer and approximately 263,000 cells were plated per well in Collagen I coated 24 well plate (Corning 354408). Maintenance medium was replaced 4 hours after plating and replaced again on the second day. On the third day, cells were treated with 100ug/ml CHX (Sigma C4859-1ml) or DMSO (Sigma D2438-10ml) control for 3 hours to inhibit NMD, before proceeding to cell lysis and RNA extraction.

### RNA extraction and QC

RNA extraction was performed using RNeasy micro kit (Qiagen 74004) according to the manufacturer’s protocol and eluted in 15ul nuclease-free water. RNA quantification and integrity were measured using RNA ScreenTape and associated reagents (Agilent 5067-5576; Agilent 5067-5577) on TapeStation. Samples with RIN ≥ 9.3 were advanced to long-read RNA-seq.

### RT-(q)PCR

cDNA synthesis was performed with 50-500ng total RNA input using SuperScript VILO Master Mix (Thermo 11755500) according to the manufacturer’s protocol. Semi-quantitative RT-PCR was performed using SRSF3 poison exon splicing to confirm the efficacy of NMD inhibition, using Platinum II Hot-Start PCR Master Mix (Thermo 14000012) and customized primers (Fwd 5’-GAGTGGAACTGTCGAATGGTG-3’; Rev 5’-GGCTGCGAGAGAAGCTTC-3’) according to manufacturers’ protocol. RT-PCR products were analyzed using D1000 ScreenTape and associated reagents (Agilent 5067-5582; Agilent 5067-5583) running on Agilent TapeStation and quantified using associated analysis software. PSI were calculated using PCR band representing exon inclusion divided by the sum of exon skipping and exon inclusion bands. RT-qPCR was performed for selected transcripts using customized primer probe sets with TaqMan Gene expression Master Mix (Thermo 4369016) running on QuantStudio 7 according to manufacturers’ protocol. qPCR analyses were performed using 2^(-ddCt) methods. HPRT1 was used as the housekeeping reference gene using validated Taqman Assay (Thermo 4331182 Assay ID Hs02800695_m1). Customized primer and probe sequences were listed in **Supplementary Table 2**.

### Long-read cDNA sequencing

Full-length transcriptome libraries were generated from 500 ng total RNA in a total volume of 10 µL (nuclease-free water), using a modified protocol based on the Oxford Nanopore Technologies (ONT) cDNA-PCR barcoding kit (SQK-PCB114.24). Specifically, full-length cDNA was amplified using KAPA HiFi HotStart ReadyMix instead of LongAmp polymerase for 12 cycles under the following conditions: Initial denaturation at 95 °C for 3min, followed by 12 cycles of denaturation at 98 °C for 20 s, annealing at 62 °C for 15 s, and extension at 72 °C for 6 min, and a final extension step at 72 °C for 6 min, then held at 4 °C. After amplification, libraries were quantified with the Qubit HS dsDNA kit and assessed for quality using the Agilent Genomic DNA ScreenTape assay on the TapeStation. Mass concentration (ng/µL) and average fragment length (bp; calculated with the Agilent software over a 200 bp–15 kb range) were used to calculate molarity and pool the libraries. For pooling, the two libraries from the same donor (DMSO- and CHX-treated) were combined to give a loading amount of 50 fmol per flow cell. In total, data were generated from 45 ONT R10.4.1 flow cells (FLO-MIN114), each sequenced for 72 hours on GridION Mk1 sequencer. Data acquisition and base calling were performed using MinKNOW (version 24.06.10) [40], Bream (version 8.0.9), Configuration (version 6.0.13), Dorado (version 7.4.12) [41], and MinKNOW Core (version 6.0.8).

### Donor blinding

Internal donor IDs were replaced with blinded labels (Donor_Healthy_1 through 6, Donor_Diseased_1 through 6) from a fixed lookup table, before any figure, table or summary statistic was generated, and before any file left the originating team.

### RNA-sequencing data preprocessing

Libraries were sequenced on an Oxford Nanopore GridION in weekly batches over two months. Data processing and quality control (QC) were performed per batch as the data arrived. Eighteen libraries had insufficient read depth in the first sequencing round and were resequenced. Once all libraries had been received and had passed QC, the resequenced reads were concatenated with the original reads on a per-library basis, and the combined data were processed together.

Reads were processed with an in-house long-read RNA-seq pipeline, implemented in Nextflow (v25.04.6) [42] with modular processes and pinned tool versions (Figure 1B). Full-length reads were identified, oriented, trimmed and rescued with Pychopper (v2.7.10) [43] and read quality was assessed with FastQC (v0.12.1) [44] and NanoPlot (v1.44.1) [45]. Reads were aligned to the reference genome with splice-aware minimap2 (v2.28) [46], and the BAM files were sorted, indexed and summarized with SAMtools (v1.22.1) [47]. Post-alignment QC and visualization were done with NanoPlot, BEDtools [48] and UCSC utilities [49], which also generated the BED, bigBed and bigWig files used as coverage tracks. Genes and transcripts were detected with StringTie2 [50] and quantified with featureCounts (v2.1.1) [51]. featureCounts was run against the aligned BAM files in two passes: gene-level counts were assigned to exon features grouped by gene_id, and transcript-level counts to transcript features grouped by transcript_id, with gene_id also reported. The assembled transcript models were assessed against the reference annotation and genome with SQANTI3 (v5.5; see below) [24], and MultiQC (v1.6) [52] aggregated the QC, quantification and transcript-assessment summaries.

### Sequencing quality control

Data quality was assessed for every library. Usable reads per library ranged from 2.1 to 18.3 million. One DMSO library had fewer than 3 million usable reads and could not be resequenced because no RNA remained; it was retained. After Pychopper, 86-95% of reads were retained and 85-95% were assigned to features. Read length averaged 921-1,228 nt (median 721-966 nt; N50 1,152-1,579 nt), with an error rate of about 2.0-2.7% and a duplication rate of 34-60%; at least five libraries had very long reads (over 35 kb). The 1,000 most highly expressed genes accounted for 69-78% of reads, and a gene was counted as detected at a threshold of 3 reads. Reads were mostly protein coding, although more mapped to the mitochondrial genome and to chromosomes 11 and 19 than expected. PC3 and PC4 separated libraries by donor with some overlap. Resequenced libraries, concatenated with their original reads, lay close to the rest of their group, and PCA within each treatment separated libraries by donor.

### Transcript structural classification (SQANTI3)

The StringTie-merged assembly (stringtie.merged.gtf) was classified against the Ensembl GRCh38 reference annotation with SQANTI3 [24], which assigns each assembled transcript to one of nine structural categories relative to the reference: full-splice match, incomplete-splice match, novel in catalog, novel not in catalog, fusion, genic, genic-intron, antisense and intergenic. Of the 422,216 assembled transcripts, 422,055 received a classification. Every reference-matched transcript carries an identifier from Ensembl release 113, the release used throughout.

SQANTI3 was run without its optional orthogonal evidence inputs - no short-read coverage, CAGE peak set, polyA site set or polyA motif list was supplied, and the corresponding columns of the classification table are empty for every transcript. The structural categories therefore rest on comparison of splice junctions and transcript ends to the reference annotation alone, without independent support for transcription start or polyadenylation sites. Coding potential is derived from the separate prediction described below.

### Differential gene expression (DGE) analysis

Statistical analyses were performed in R [53]. Gene-level counts were analyzed in DESeq2 [54]. An expression filter (≥2 reads in ≥3 samples) was applied separately within each comparison’s own 36-sample subset. Because read depth per library was modest, a deliberately permissive threshold was used (at least 2 reads in at least 3 libraries); a stricter cutoff would have removed many genes whose expression is real but sampled at low depth, so the tested gene sets include low-count genes whose fold changes are less precise. The four comparisons therefore do not draw from an identical gene set: 27,216 genes passed the filter for the DMSO MASH versus Healthy comparison, against 28,945 for CHX MASH versus Healthy.

Four comparisons were run, each with its own design formula and sample subset:

DMSO: MASH vs. Healthy. DMSO-arm samples only (36 samples - 18 MASH, 18 Healthy); design ∼condition.

CHX: MASH vs. Healthy. CHX-arm samples only (36 samples - 18 MASH, 18 Healthy); design ∼condition.

Healthy: CHX vs. DMSO. Healthy donors only (36 samples - 18 CHX, 18 DMSO); design ∼treatment + donor.

MASH: CHX vs. DMSO. MASH donors only (36 samples - 18 CHX, 18 DMSO); design ∼treatment + donor.

Donor was included as a blocking covariate in the within-condition treatment comparisons (CHX versus DMSO), since each donor contributed both a DMSO and a CHX replicate set. Donor was not included as a covariate in the condition comparisons (MASH versus Healthy), because each donor is exclusively Healthy or MASH, so donor is nested within, and cannot be modeled independently of, condition. Significance was assessed using DESeq2’s Wald test on the named contrast, with Benjamini-Hochberg-adjusted P values (significance threshold 0.05). Variance-stabilizing transformation (blind = TRUE) was used only for visualization (the gene-level clustering heatmaps of Figure 4B), not for significance testing.

### Gene set enrichment analysis

Genes were ranked by DESeq2 log2 fold change, unrounded and taken directly from the fitted model, and tested against the MSigDB [55] C5 GO:BP collection [56] using fgsea [57]. Gene sets were restricted to 10 to 500 genes in the ranking and significance was assessed at a Benjamini-Hochberg-adjusted P value below 0.05. Loci carrying a compound, space-concatenated StringTie gene symbol (35 to 37% of rows per comparison) were handled in two ways. Where the compound name held a single Ensembl gene with a known symbol (5,988 to 5,997 loci per comparison, the remainder of the name being the locus’s own novel identifier or an unnamed Ensembl tag), the locus was renamed to that gene’s symbol and kept in the ranking. Where it held two or more genes (4,035 to 4,107 rows per comparison), it could not be matched to a single MSigDB gene symbol and was excluded before ranking. When a symbol occurred more than once, the entry with the highest log2 fold change was kept. 4,224 to 4,319 sets were scored per comparison, and broad sets above 500 genes in the ranking, including cell activation, inflammatory response, locomotion and circulatory system development, were not tested. With eps = 0, fgsea returned no score for 5, 12, 70 and 140 sets in the DMSO, CHX, Healthy and MASH comparisons (unbalanced gene-level statistics). As fgsea advises, these sets were refitted on their own with more permutations - first 10,000 and then, for sets still unscored, 100,000 simple permutations, with all other settings unchanged. Sets that already had a P value kept it. 0, 3, 15 and 23 sets remained unscored and were excluded, and Benjamini-Hochberg adjusted P values were recomputed over all scored sets. The random seed (54323) was reset before every fgsea call, refits included. GSEA was run for each of the four comparisons.

### Differential transcript expression (DTE) analysis

Transcript-level counts (the full, pre-filter object - 422,216 transcripts across 72 samples) were filtered per comparison (≥2 reads in ≥3 samples within that comparison’s own subset) and analyzed with DESeq2, using the same design/contrast setup as the gene-level analysis above. A variance-stabilizing transformation of these transcript-level counts (blind = TRUE) was used for visualization only. Supplementary Figure 2A shows a principal component analysis of the 500 most variable transcripts across all 72 samples.

### Differential transcript usage (DTU) analysis

Isoform usage was modeled with DRIMSeq [27], and stageR [58] provided two-stage FDR control- gene-level screening followed by transcript-level confirmation. This was performed for each of the same four comparisons used above (Table 2). DRIMSeq’s expression and replicate filter was applied before fitting. All four comparisons used the same filter: min_samps_gene_expr = 3, min_samps_feature_expr = 3, min_gene_expr = 3, min_feature_expr = 1 and min_samps_feature_prop = 3, with the remaining settings at their DRIMSeq defaults. Before stage-2 confirmation, transcripts whose proportion across samples had a standard deviation below 0.1 were assigned a P value of 1, so that genes could not be confirmed on the basis of an essentially invariant isoform. Stage-wise adjustment used stageR’s “dtu” method at a target OFDR of 0.05. The model formulas were ∼treatment + donor for the two treatment comparisons and ∼condition for the two disease comparisons, with the random seed set to 12345. The Healthy, DMSO and CHX analyses grouped transcripts by Ensembl gene (or by StringTie locus where no Ensembl gene exists), whereas the MASH analysis grouped them by StringTie locus only. To compare the Healthy and MASH gene lists, each MASH locus was mapped to the Ensembl genes of its annotated transcripts, and a gene was counted as shared if either the Ensembl or the locus identifier matched

### Machine learning prediction of transcript biotype

We assigned transcript biotypes using two classifiers applied as a cascade: (1) a sequence-type model, differentiating between coding (cDNA) and non-coding RNA (ncRNA), followed by (2) a nonsense mediated decay (NMD) model, differentiating protein-coding and NMD. Both are convolutional networks fine-tuned from the Saluki architecture and operate on transcript sequence alone, allowing application to novel, unannotated isoforms [59].

We derived training data for each model independently from human Ensembl annotation (GRCh38) via BioMart [60]. For the sequence-type model, we labelled Ensembl “ncrna” biotypes non-coding and all others cDNA; we dropped coding sub-biotypes with fewer than 20 transcripts, restricted transcripts to TSL 1–3 and removed duplicate sequences. This resulted in n = 227,304; 78.5% coding. For the NMD model, we used “protein_coding” and “nonsense_mediated_decay” transcripts at TSL 1–2 (n = 24,450; 83.0% protein-coding). We encoded each transcript as a fixed-length tensor of 12,288 nucleotides (99th percentile of transcript length; zero-padded) comprising four one-hot nucleotide tracks, a codon-start track, and — for the coding-type model only — a splice-junction track. For the codon-start track, we used the highest-scoring position from pretrained TIS Transformer as the predicted translation start; we one-hot encoded the first nucleotide of each codon through the first in-frame stop, or transcript end if none was found [61]. We fine-tuned the models with class-weighted binary cross-entropy for 20 and 15 epochs respectively, retaining all other hyperparameters from the pretrained model. We defined train/validation/test splits by chromosome (test: 1, 7; validation: 2, 9) to prevent leakage between isoforms of the same gene.

On held-out chromosomes the sequence-type model achieved balanced accuracy 0.871, AUROC 0.942 and average precision 0.98; the coding-type model achieved balanced accuracy 0.897, AUROC 0.960 and average precision 0.990. We evaluated each model against its own ground-truth labels; we encoded PHH transcripts identically, scored them with the sequence-type model, and scored those predicted coding with the coding-type model using a threshold of 0.3.

## Code and data availability

The RNA-seq analysis code and model training code were developed internally at GSK and are proprietary; they are not publicly available. The training datasets were derived from public Ensembl data (GRCh38) via BioMart, as described in the Methods, which allow the training corpora to be regenerated. The RNA-seq workflow is also described in the Methods. Requests for access to the code for academic, non-commercial use, or for further information, may be directed to the corresponding author and will be considered subject to GSK policies and any necessary data-use agreements.

## Acknowledgements

The authors would like to acknowledge additional investigation, methodology, support and scientific discussion from Boyko Kakaradov, Katrina Wisdom, Katja Remlinger, Caitlyn Nguyen, Wensheng Xie, Gregory Gatto, Daniel Sweet, Mark Harpel, Steve Atkinson, Sanjay Kumar.

## Authorship contributions

**XC**: Conceptualization, Investigation, Methodology, Formal analysis, Visualization, Writing – original draft. **GK**: Conceptualization, Investigation, Methodology, Formal analysis, Visualization, Writing – original draft. **ZZ**: Investigation, Methodology, Writing – methods. **CQ**: Investigation, Methodology, Writing – methods. **CT**: Investigation. **ARM**: Investigation, Formal analysis, Writing – methods. **SR**: Supervision, Writing – review and editing. **AL**: Supervision. **JA**: Methodology, Writing – methods. **FG**: Supervision, Writing – review and editing. **EL**: Supervision, Writing – review and editing. **QL**: Conceptualization, Supervision, Writing – review and editing. **JI**: Conceptualization, Supervision, Writing – review and editing.

