## Supplemental Information for "Full-length transcript sequencing maps RNA isoform diversity in primary human hepatocytes"

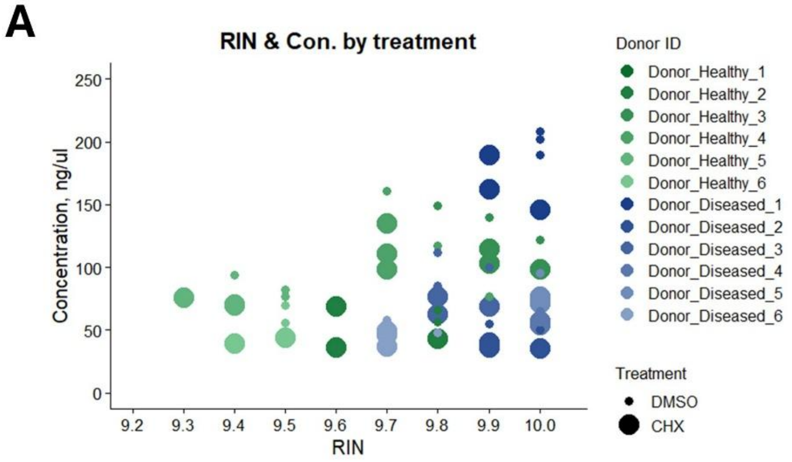


**Supplementary Figure 1. RNA quality and yield QC for LRS**. **(A)** Plot summarizing RNA integrity and concentrations of RNA samples from healthy and diseased PHHs used in LRS.

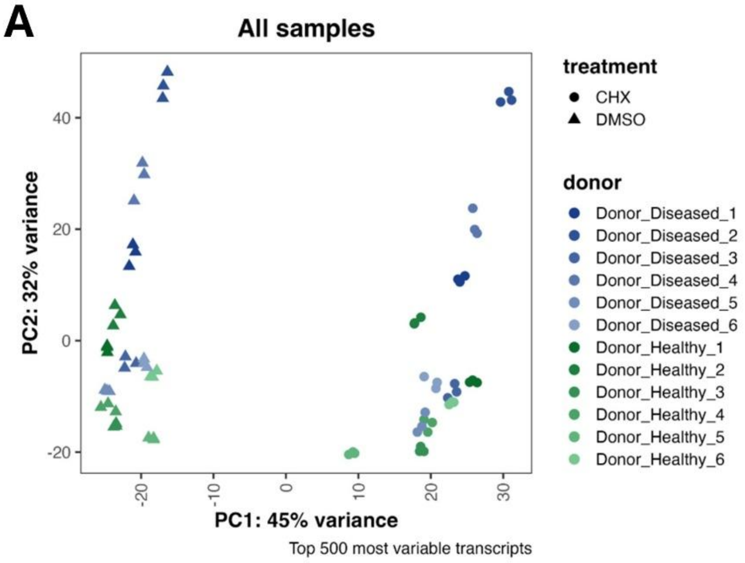


**Supplementary Figure 2. LRS data QC. (A)** Principal component analysis of variance-stabilized transcript-level counts for the 500 most variable transcripts across all 72 libraries, colored by donor, with point shape indicating treatment. PC1 and PC2 account for 45% and 32% of the variance.

**A**

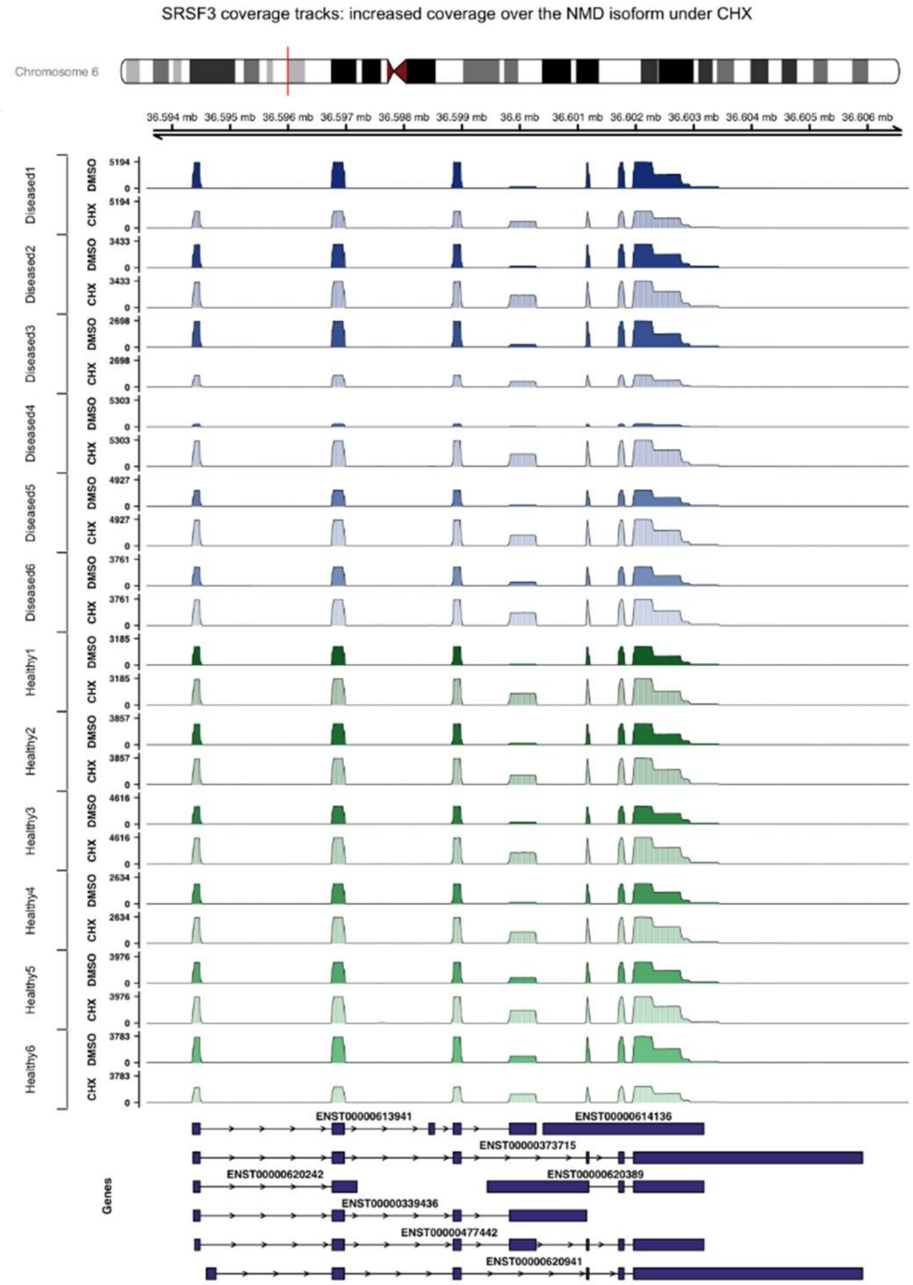

SRSF3 coverage tracks: increased coverage over the NMD isoform under CHX
Chromosome 6
36.594 mb
36.595 mb
36.596 mb
36.597 mb
36.598 mb
36.599 mb
36.6 mb
36.601 mb
36.602 mb
36.603 mb
36.604 mb
36.605 mb
36.606 mb
Diseased1
DMSO 5194 0
CHX 5194 0
Diseased2
DMSO 3433 0
CHX 3433 0
Diseased3
DMSO 2698 0
CHX 2698 0
Diseased4
DMSO 5303 0
CHX 5303 0
Diseased5
DMSO 4927 0
CHX 4927 0
Diseased6
DMSO 3761 0
CHX 3761 0
Healthy1
DMSO 3185 0
CHX 3185 0
Healthy2
DMSO 3857 0
CHX 3857 0
Healthy3
DMSO 4616 0
CHX 4616 0
Healthy4
DMSO 2634 0
CHX 2634 0
Healthy5
DMSO 3976 0
CHX 3976 0
Healthy6
DMSO 3783 0
CHX 3783 0
Genes
ENST00000613941
ENST00000614136
ENST00000373715
ENST00000620242
ENST00000620389
ENST00000339436
ENST00000477442
ENST00000620941


**B**

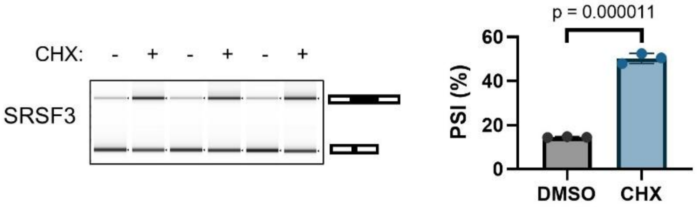

CHX: - + - + - +
SRSF3
p = 0.000011
PSI (%)
60
40
20
0
DMSO
CHX

**Supplementary Figure 3. CHX enables the detection of NMD transcripts in PHHs.** **(A)** Read coverage over the *SRSF3* locus (chromosome 6, 36.594 to 36.606 Mb) for all 12 donors, with a DMSO and a CHX track per donor and a shared y-axis maximum within each donor. Track color distinguishes Healthy from MASH donors. Annotated *SRSF3* transcripts are shown beneath the coverage tracks. Each track shows replicate 1 of that donor and treatment. Coverage over the NMD-annotated isoform increases under CHX. **(B)** Semi-quantitative RT-PCR validation of positive control SRSF3 NMD transcripts. PSI, percent-spliced in. Unpaired t-test with p value displayed.

**A**

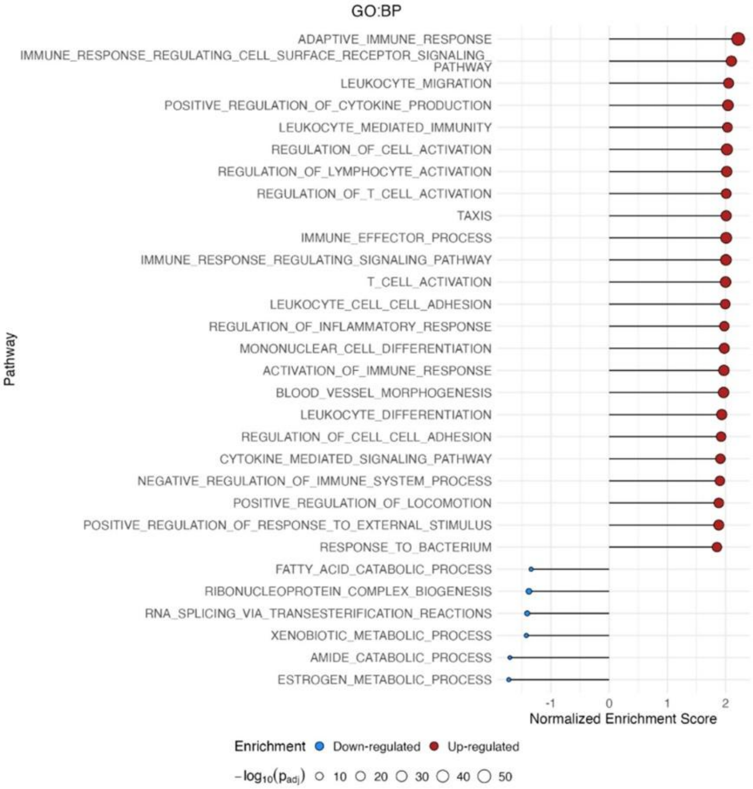

GO:BP
Pathway
ADAPTIVE_IMMUNE_RESPONSE
IMMUNE_RESPONSE_REGULATING_CELL_SURFACE_RECEPTOR_SIGNALING_PATHWAY
LEUKOCYTE_MIGRATION
POSITIVE_REGULATION_OF_CYTOKINE_PRODUCTION
LEUKOCYTE_MEDIATED_IMMUNITY
REGULATION_OF_CELL_ACTIVATION
REGULATION_OF_LYMPHOCYTE_ACTIVATION
REGULATION_OF_T_CELL_ACTIVATION
TAXIS
IMMUNE_EFFECTOR_PROCESS
IMMUNE_RESPONSE_REGULATING_SIGNALING_PATHWAY
T_CELL_ACTIVATION
LEUKOCYTE_CELL_CELL_ADHESION
REGULATION_OF_INFLAMMATORY_RESPONSE
MONONUCLEAR_CELL_DIFFERENTIATION
ACTIVATION_OF_IMMUNE_RESPONSE
BLOOD_VESSEL_MORPHOGENESIS
LEUKOCYTE_DIFFERENTIATION
REGULATION_OF_CELL_CELL_ADHESION
CYTOKINE_MEDIATED_SIGNALING_PATHWAY
NEGATIVE_REGULATION_OF_IMMUNE_SYSTEM_PROCESS
POSITIVE_REGULATION_OF_LOCOMOTION
POSITIVE_REGULATION_OF_RESPONSE_TO_EXTERNAL_STIMULUS
RESPONSE_TO_BACTERIUM
FATTY_ACID_CATABOLIC_PROCESS
RIBONUCLEOPROTEIN_COMPLEX_BIOGENESIS
RNA_SPLICING_VIA_TRANSESTERIFICATION_REACTIONS
XENOBIOTIC_METABOLIC_PROCESS
AMIDE_CATABOLIC_PROCESS
ESTROGEN_METABOLIC_PROCESS
-1 0 1 2
Normalized Enrichment Score
Enrichment Down-regulated Up-regulated
$-\log_{10}(p_{adj})$ 10 20 30 40 50


**B**

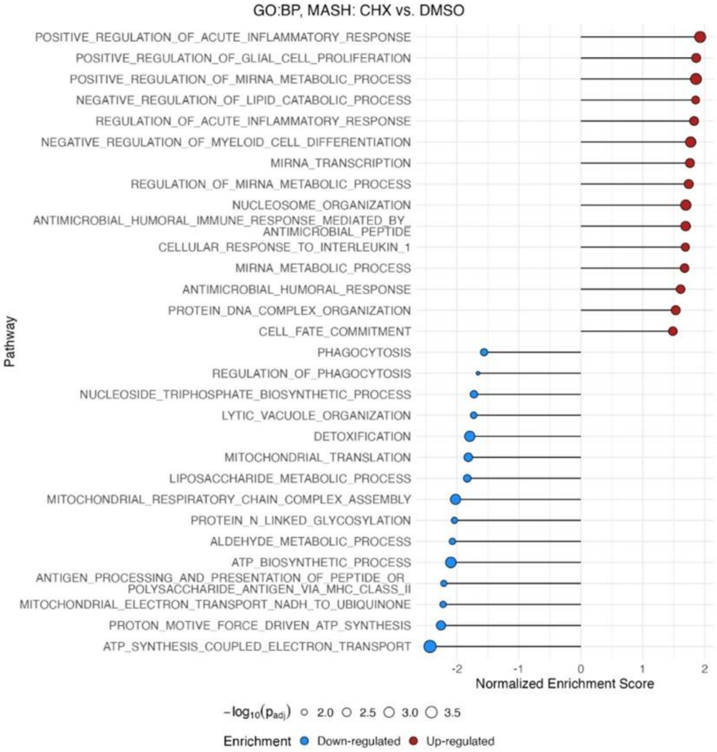

GO:BP, MASH: CHX vs. DMSO
Pathway
POSITIVE_REGULATION_OF_ACUTE_INFLAMMATORY_RESPONSE
POSITIVE_REGULATION_OF_GLIAL_CELL_PROLIFERATION
POSITIVE_REGULATION_OF_MIRNA_METABOLIC_PROCESS
NEGATIVE_REGULATION_OF_LIPID_CATABOLIC_PROCESS
REGULATION_OF_ACUTE_INFLAMMATORY_RESPONSE
NEGATIVE_REGULATION_OF_MYELOID_CELL_DIFFERENTIATION
MIRNA_TRANSCRIPTION
REGULATION_OF_MIRNA_METABOLIC_PROCESS
NUCLEOSOME_ORGANIZATION
ANTIMICROBIAL_HUMORAL_IMMUNE_RESPONSE_MEDIATED_BY_ANTIMICROBIAL_PEPTIDE
CELLULAR_RESPONSE_TO_INTERLEUKIN_1
MIRNA_METABOLIC_PROCESS
ANTIMICROBIAL_HUMORAL_RESPONSE
PROTEIN_DNA_COMPLEX_ORGANIZATION
CELL_FATE_COMMITMENT
PHAGOCYTOSIS
REGULATION_OF_PHAGOCYTOSIS
NUCLEOSIDE_TRIPHOSPHATE_BIOSYNTHETIC_PROCESS
LYTIC_VACUOLE_ORGANIZATION
DETOXIFICATION
MITOCHONDRIAL_TRANSLATION
LIPOSACCHARIDE_METABOLIC_PROCESS
MITOCHONDRIAL_RESPIRATORY_CHAIN_COMPLEX_ASSEMBLY
PROTEIN_N_LINKED_GLYCOSYLATION
ALDEHYDE_METABOLIC_PROCESS
ATP_BIOSYNTHETIC_PROCESS
ANTIGEN_PROCESSING_AND_PRESENTATION_OF_PEPTIDE_OR_POLYSACCHARIDE_ANTIGEN_VIA_MHC_CLASS_II
MITOCHONDRIAL_ELECTRON_TRANSPORT_NADH_TO_UBIQUINONE
PROTON_MOTIVE_FORCE_DRIVEN_ATP_SYNTHESIS
ATP_SYNTHESIS_COUPLED_ELECTRON_TRANSPORT
-2 -1 0 1 2
Normalized Enrichment Score
$-\log_{10}(p_{adj})$ 2.0 2.5 3.0 3.5
Enrichment Down-regulated Up-regulated

**Supplementary Figure 4. Gene set enrichment analysis against the MSigDB C5 GO:BP collection. (A)** DMSO baseline, MASH versus Healthy comparison. **(B)** MASH donors, CHX versus DMSO comparison. The 30 most significant gene sets are shown, up to 15 in each direction (slots that one direction cannot fill are given to the other), ordered by normalized enrichment score and scaled by minus log10 adjusted P value.

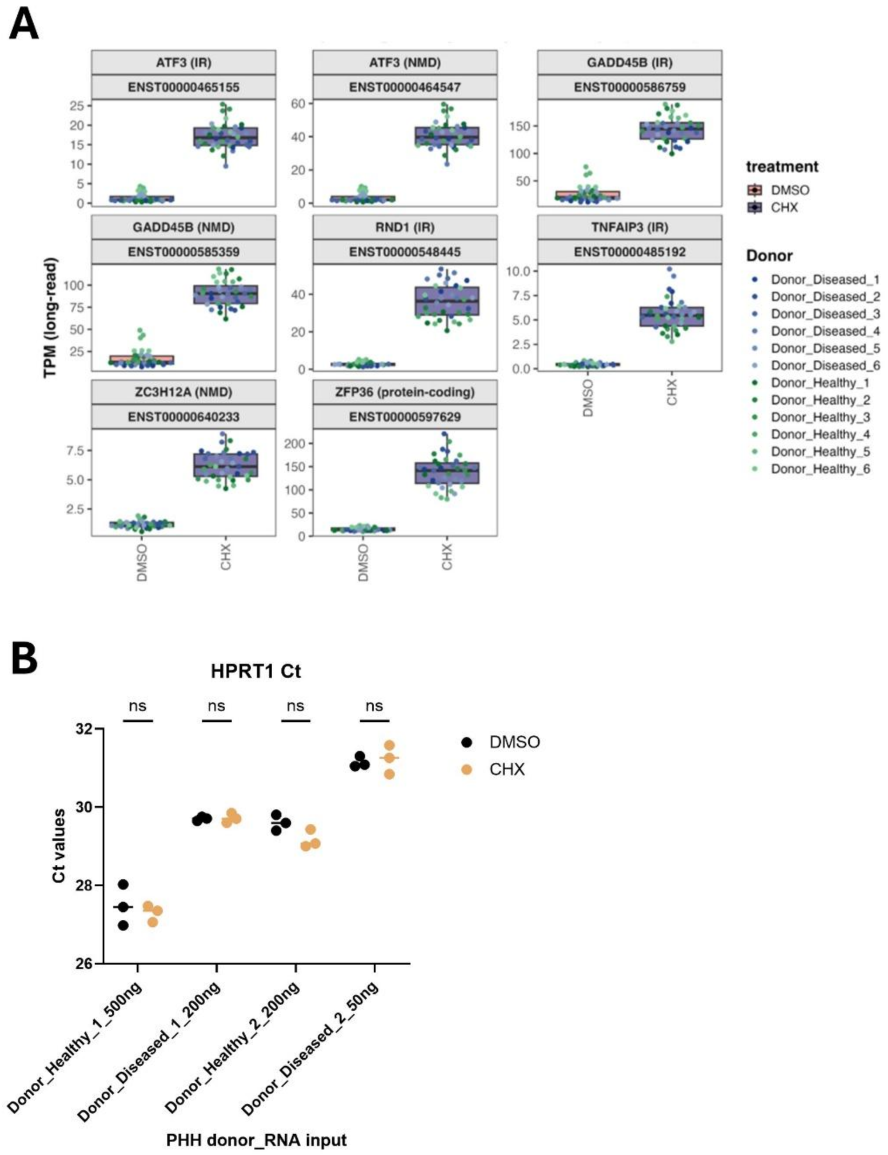


**Supplementary Figure 5. CHX-sensitive transcript validation. (A)** Long-read TPM under DMSO and CHX for the eight transcripts selected for qPCR validation. Boxes are filled by treatment and points are individual libraries, colored by donor. **(B)** qPCR analysis of housekeeping reference gene HPRT1 (Ct values displayed) in CHX or DMSO control-treated samples with various RNA input ranging from 50 ng to 500 ng. Data are mean ± SD (n = 3). Unpaired t-test. ns, not significant.

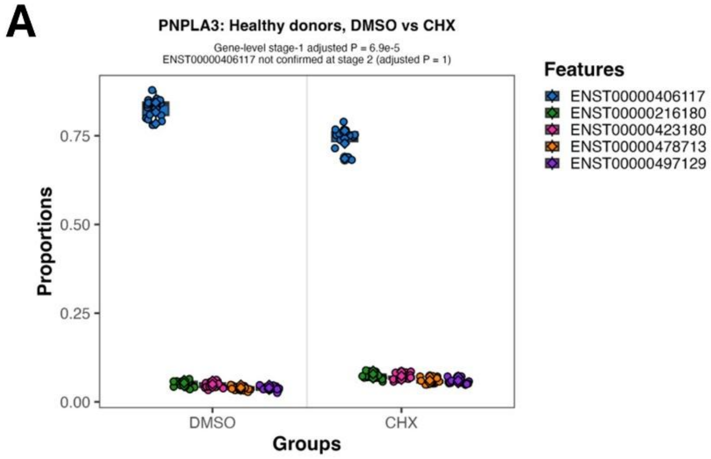


**Supplementary Figure 6. PNPLA3 transcript usage analysis. (A)** Transcript proportions for *PNPLA3* in Healthy donors; its dominant isoform ENST00000406117 falls from a mean of 82.5% under DMSO to 74.0% under CHX. *PNPLA3* clears stage-1 screening (gene-level adjusted $P = 6.9 \times 10^{-5}$), but this isoform is not confirmed at stage 2, because its proportion varies too little across samples to pass the standard-deviation filter; it is shown to illustrate the shape of a usage shift, not as a confirmed event.

**Supplementary Table 1. Top 10 enriched GO:BP gene sets, in DMSO baseline MASH versus Healthy comparison.** Ordered by adjusted P. NES, normalized enrichment score.

| Pathway | NES | padj | Size |
|---|---|---|---|
| Adaptive immune response | 2.22 | 4.7e-51 | 388 |
| Regulation of cell activation | 2.02 | 2.4e-34 | 446 |
| Immune effector process | 2.01 | 4.1e-32 | 432 |
| Positive regulation of cytokine production | 2.04 | 4.3e-31 | 361 |
| Immune response regulating signaling pathway | 2.01 | 8.3e-31 | 404 |
| T cell activation | 2.00 | 7.0e-30 | 407 |
| Activation of immune response | 1.97 | 1.1e-28 | 414 |
| Blood vessel morphogenesis | 1.97 | 1.4e-28 | 432 |
| Regulation of lymphocyte activation | 2.02 | 1.9e-28 | 359 |
| Immune response regulating cell surface receptor signaling pathway | 2.10 | 2.2e-27 | 264 |

**Supplementary Table 2. RT-qPCR primer probe sequences used in this study.**

| Transcript_ID | Fwd Primer | Rev Primer | Probe 5' 6-FAM/ZEN™/3' IB™FQ |
| --- | --- | --- | --- |
| ENST00000597629 | CTCATGGCCAACCGTTACA | TATATCGTGGGCTGGACTCA | /56-FAM/TCTGACTGC/ZEN/CATCTACGAGAGCCT/3IABkFQ/ |
| ENST00000464547 | AAACCCAGTGCTGCTCTC | CAGTTCAGCATTCACACTTTCC | /56-FAM/CCCATCTTC/ZEN/CTCTCGCAGCTTGAT/3IABkFQ/ |
| ENST00000585359 | TGTACGAGTCGGCCAAGTT | CCTCCTCCTCCTCGTCAATG | /56-FAM/CCACGCTGT/ZEN/CTGGGTCCATTCATC/3IABkFQ/ |
| ENST00000640233 | GCTCATGTACTCCTTCGTCAATG | GCAAAGAACTCTCTGGAGGTG | /56-FAM/AGCAATTAG/ZEN/AAGTCCCTGCATGGCT/3IABkFQ/ |
| ENST00000485192 | TGGCTAAGCGAAGCATACTC | ACAGCTGGGAATCTGCTAAC | /56-FAM/AAACACCAG/ZEN/AAACCTCCAGTGGGA/3IABkFQ/ |
| ENST00000548445 | GCGTCCCAGAGCCATTT | CTGAGCCTTCCAGGTAGATTTC | /56-FAM/AGCTGCTTT/ZEN/GCTATTGCACAACCC/3IABkFQ/ |
| ENST00000586759 | GTCGGACTACCGTTGGTTTC | GCTCTTCCAGCGTCATGTT | /56-FAM/TGGCGAGGA/ZEN/TAATCCAGGAAGTTGC/3IABkFQ/ |
| ENST00000465155 | TCTAGCCTTACCCTTCCTCTC | GGCCCTTCTTGGGAAACTATAA | /56-FAM/ACGCCTGTC/ZEN/TTCACCAGCTTCAT/3IABkFQ/ |
